# CoSR complements expression maps with local spatial-change estimates in spatial transcriptomics

**DOI:** 10.64898/2026.12.09.772460

**Authors:** Shaopeng Huang, Pei Nie, Shunheng Zhou

## Abstract

Spatial transcriptomic maps show where genes and gene programs have elevated expression levels, but do not directly measure how expression changes across neighboring tissue locations. We introduce coordinate-associated spatial rate (CoSR), a local vector estimated from expression-derived scores and tissue coordinates by geographically weighted regression. Its magnitude and direction describe the strength and orientation of local spatial change. In mouse olfactory bulb, high CoSR magnitude preferentially localized to boundaries of gene-program-defined domains, and comparison with gradients fitted from the same expression data provided an internal consistency check. In human pulmonary fibrosis, extracellular matrix (ECM) burden increased across fibrosis-score strata, whereas normalized CoSR magnitude did not show a corresponding monotonic increase. Biological-unit summaries and tissue maps revealed distinct combinations of ECM burden and local spatial change, including ECM remodeling-dominant, epithelial-specific and mixed profiles. Matched random gene sets, program-specific residuals and local senescence–ECM coupling further examined the specificity and relationships of these spatial patterns. Together, these findings position CoSR as a framework for estimating the magnitude and direction of local spatial change in gene expression from spatial transcriptomic data. By distinguishing where gene programs have high expression levels from where they change most sharply, CoSR adds a quantitative dimension for interpreting tissue organization across distinct biological contexts.

## Introduction

Spatial transcriptomics preserves molecular measurements in anatomical context, linking each spatial observation to tissue position, histology and local architecture [1, 2]. Spatial expression maps show where genes and gene programs have elevated expression levels and can reveal domains, gradients and transition regions [3]. Here, a gene program is a prespecified group of related genes, and its spot-level program score summarizes their expression. A broad region of high expression and a narrow zone of sharp spatial change describe different aspects of the same expression field. Spatial transcriptional gradients can reveal molecular variation within diseased tissues and across tissue interfaces [4]. These spatial patterns motivate quantitative assessment of not only expression levels, but also the strength and direction of local spatial change.

Existing spatial transcriptomic methods provide complementary views of tissue organization. Spatially variable gene methods test whether molecular features exhibit spatial patterning [5–7], whereas clustering and domain methods delineate tissue regions [8–11]. Spatial toolkits characterize autocorrelation, neighborhoods and interactions [12–14], and deconvolution methods estimate cell-type mixtures [15, 16]. Benchmarking studies emphasize that resolution, diffusion and integration choices influence spatial estimates [17–20]. More recently, LSGI introduced a framework for identifying and characterizing local transcriptional gradients, including their directions, with primary applications to spatial intratumoral heterogeneity [4]. Identifying spatial patterns or gradients does not by itself establish how local change strength relates to expression levels. Examining this relationship for a predefined gene or gene program requires interpreting local spatial change alongside the corresponding expression field.

Geographically weighted regression (GWR) provides an established framework for fitting spatially weighted local models [21–24]. STExplorer applied GWR to model local relationships between molecular features, including senescence–extracellular matrix (ECM) coupling in pulmonary fibrosis [25, 26]. Such inter-feature coupling models characterize local associations between features. Estimating how a single expression field changes with tissue position addresses a different question, requiring a model in which tissue coordinates serve as predictors of the expression signal.

Here, we introduce coordinate-associated spatial rate (CoSR), which uses GWR to model gene expression or a gene-program score as a function of tissue coordinates. The fitted coordinate coefficients define a vector that quantifies the magnitude and direction of local spatial change in model-coordinate space, while the local coefficient of determination (local *R*^2^) assesses local goodness of fit. We evaluated CoSR in mouse olfactory bulb and in human lung tissue from healthy controls and individuals with idiopathic pulmonary fibrosis (IPF). In the olfactory bulb, we examined whether CoSR localizes to expression-defined transition zones and whether its vectors agree with separately fitted local gradients. In pulmonary fibrosis, we investigated whether local spatial change provides information complementary to ECM burden and fibrosis-score strata, and how its spatial patterns relate to shared-program structure and local senescence–ECM coupling. Together, these analyses examine the value of jointly interpreting expression levels and local spatial change across distinct tissue contexts.

## Results

### CoSR characterizes local spatial change alongside gene-program expression

At each tissue spot, a program score summarizes expression of the selected genes. To estimate how that score changes across nearby positions, we fitted a distance-weighted regression of neighboring scores on standardized tissue coordinates (Figure 1a). Its two coordinate coefficients define the CoSR vector at the focal spot. The vector points in the direction of steepest increase in the fitted score in model-coordinate space, and its length measures the strength of that increase. Repeating the fit across spots gives a map of local spatial change.

**Figure 1.**
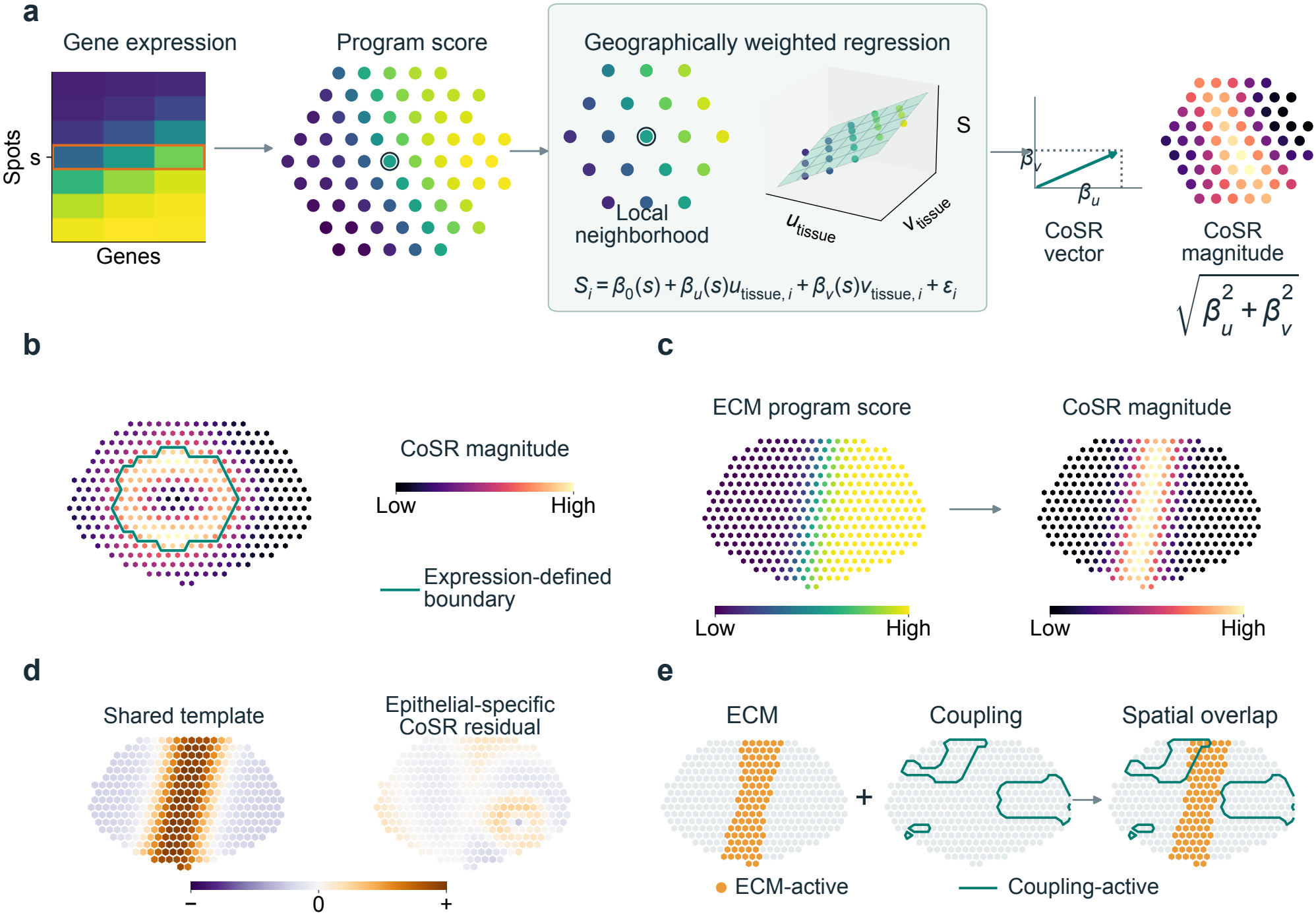
Estimation of coordinate-associated spatial rate (CoSR) and interpretation of local spatial change. All panels use synthetic spatial patterns. **(a)** Each matrix row represents a spot and each column a program gene. Scoring each row produces the program-score map: the highlighted row gives the score at the outlined spot *s*. A distance-weighted regression relates neighboring scores to their tissue coordinates. Its two slopes form the CoSR vector at *s*. Repeating the fit across spots maps the vector magnitude. **(b)** In the olfactory bulb schematic, spot color shows CoSR magnitude. The contour marks a domain boundary derived from smoothed program scores, providing a reference for locating sharp changes near the domain margin. **(c)** The steepest transition in ECM program score (left) coincides with the highest CoSR magnitude (right). CoSR magnitude is low on both the high-score and low-score plateaus, where neighboring spots have similar scores. **(d)** The shared template (left) gives the median standardized CoSR magnitude at each spot across all programs except epithelial stress. This template and the tissue coordinates predict the standardized epithelial stress CoSR magnitude. The residual (right) shows where the epithelial stress score changes more sharply than predicted (orange), less sharply (purple), or about as predicted (white). **(e)** Orange spots mark the top 25% by ECM CoSR magnitude. The green contour encloses the top 25% by the local coupling coefficient from regression of senescence score on ECM score. Orange spots inside the contour meet both criteria. In lung tissue, activity requires a value above the measure-specific healthy-control threshold (HC95) and a local model fit of *R*^2^ ≥ 0.10.

The schematic for the olfactory bulb analysis shows how an expression-defined boundary serves as a reference for interpreting CoSR magnitude (Figure 1b). In the measured tissue, we tested for boundary enrichment and compared vector directions with separately fitted gradients (Figures 2 and 3).

**Figure 2.**
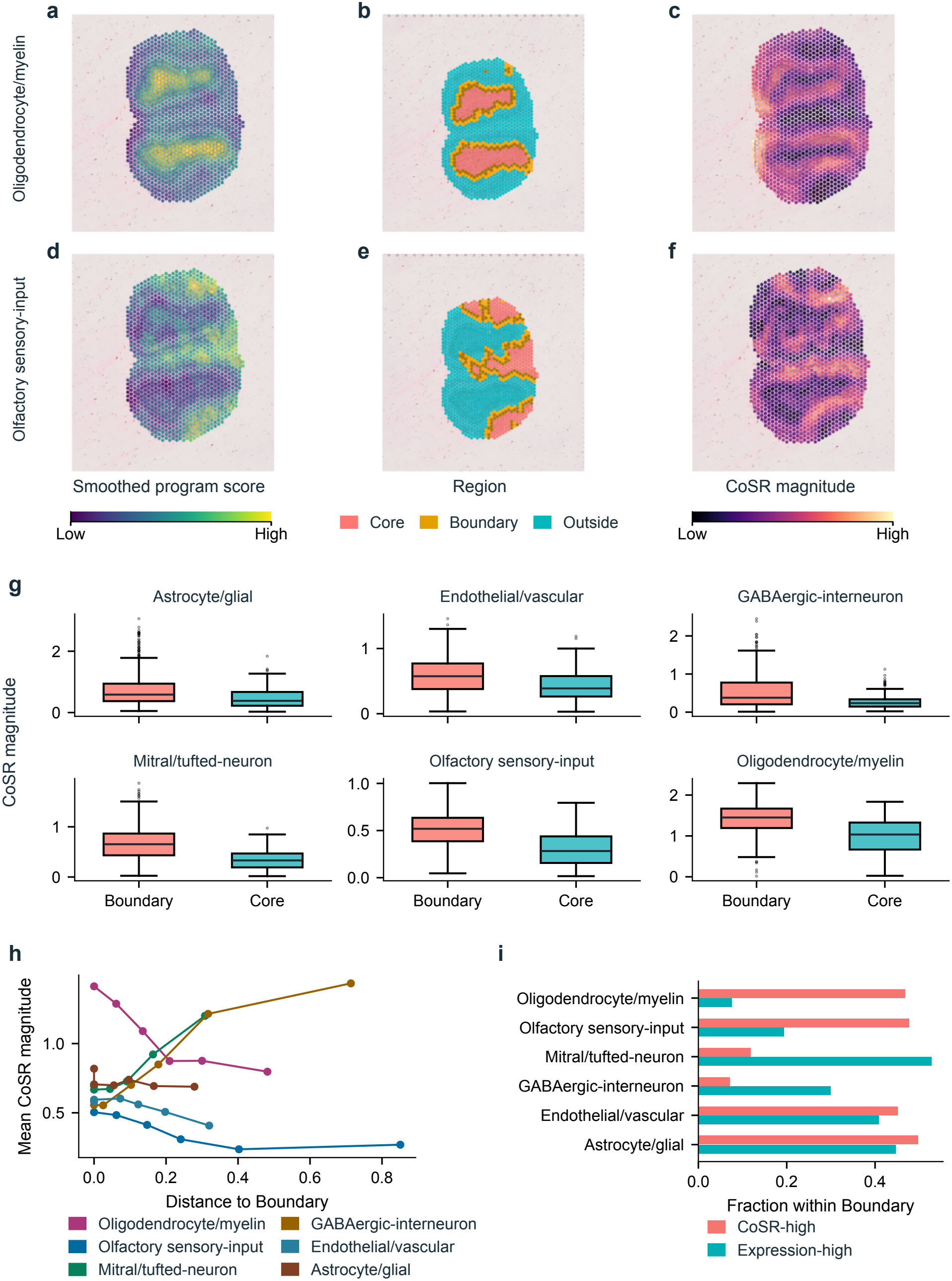
CoSR localization relative to gene-program boundaries in the mouse olfactory bulb. (a–f). Smoothed program score (a,d), Core/Boundary/Outside classification (b,e), and CoSR magnitude (c,f), for Oligodendrocyte/myelin (a–c) and Olfactory sensory-input (d– f). Low–High color bars indicate relative values within each map; numerical comparisons use g–i. Core lies inside the high-expression domain, Boundary spans both margins, and Outside lies beyond the band (eight-neighbor rules in Methods). **(g)** Spot-level CoSR magnitude distributions in Boundary and Core for all six programs. Boxes span the interquartile range, central lines are medians, whiskers extend to the most extreme observations within 1.5 interquartile ranges, and points beyond are outliers. **(h)** Six approximately equal-count distance bins per program, plotting mean CoSR magnitude against mean distance to the nearest Boundary spot in standardized tissue-coordinate units. **(i)** Fraction of CoSR-high or expression-high spots located within Boundary; each bar’s denominator is its own high-value set. Both sets use the corresponding 80th-percentile cutoff. Main maps use adaptive bandwidth 0.05. Tissue background: 10x Genomics (CC BY 4.0) [27].

**Figure 3.**
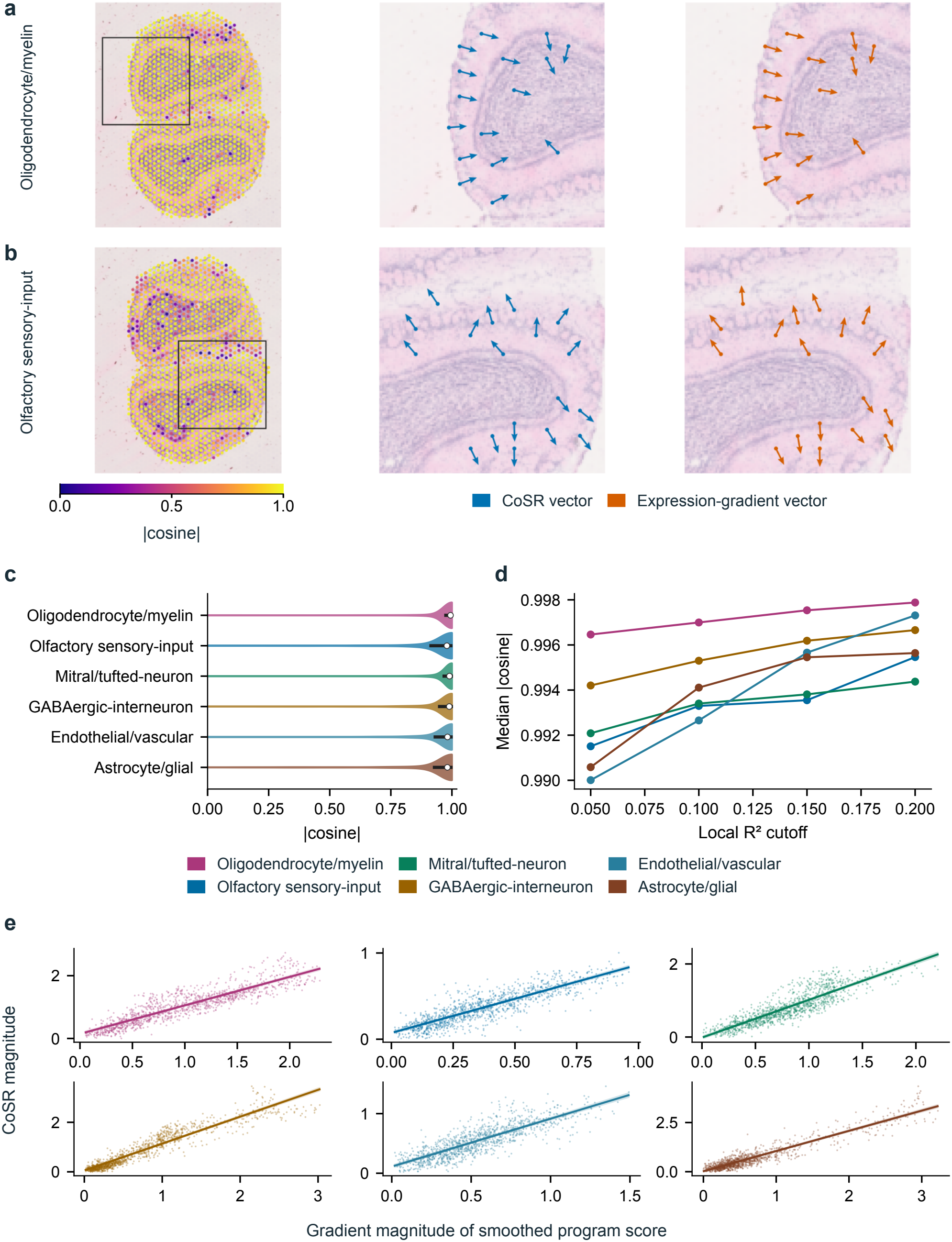
Internal consistency of CoSR direction and magnitude. (a,b). Oligodendrocyte/myelin and Olfactory sensory-input, respectively. Left: spot-level |cosine| between CoSR and expression-gradient vectors; black rectangles locate the enlarged fields. Middle and right: blue CoSR and orange expression-gradient arrows at the same selected spots. Equal arrow lengths encode direction. Arrows require CoSR-high status and local *R*^2^ ≥ 0.10, followed by spatial thinning (Methods). **(c)** Horizontal violin plots of all finite spot-pair |cosine| values (1,185 per program). Width indicates estimated density, white points mark medians, and black segments span the interquartile range; density is restricted to 0–1. **(d)** Median |cosine| among spots meeting each minimum CoSR local-*R*^2^ cutoff. **(e)** One point per finite spot pair, with gradient magnitude of smoothed program score on x and CoSR magnitude on y. Programs follow the legend order, left-to-right across the upper row then lower row. Lines are ordinary least-squares fits; shading shows conventional 95% confidence intervals for their mean fitted response. Reported associations use Spearman correlation. Violin densities were estimated using a Gaussian kernel with Scott bandwidth and boundary reflection. Both vector estimates originate from the same expression dataset. Tissue background: 10x Genomics (CC BY 4.0) [27].

Three synthetic examples introduce the lung analyses. In a single ECM score field, CoSR magnitude peaks across the transition and is low on both the high-score and low-score plateaus (Figure 1c). This distinction motivated a comparison of tissue-level ECM burden with the strength and extent of local spatial change across fibrosis-score strata (Figure 4). We then examined the epithelial stress pattern remaining after adjustment for other programs’ shared spatial pattern and tissue coordinates (Figure 1d), and the overlap of ECM-active spots with sites of local senescence–ECM coupling (Figure 1e). The corresponding tissue profiles and spatial comparisons are shown in Figures 5 and 6. Spatial remodeling here refers to variation across positions within a tissue section.

**Figure 4.**
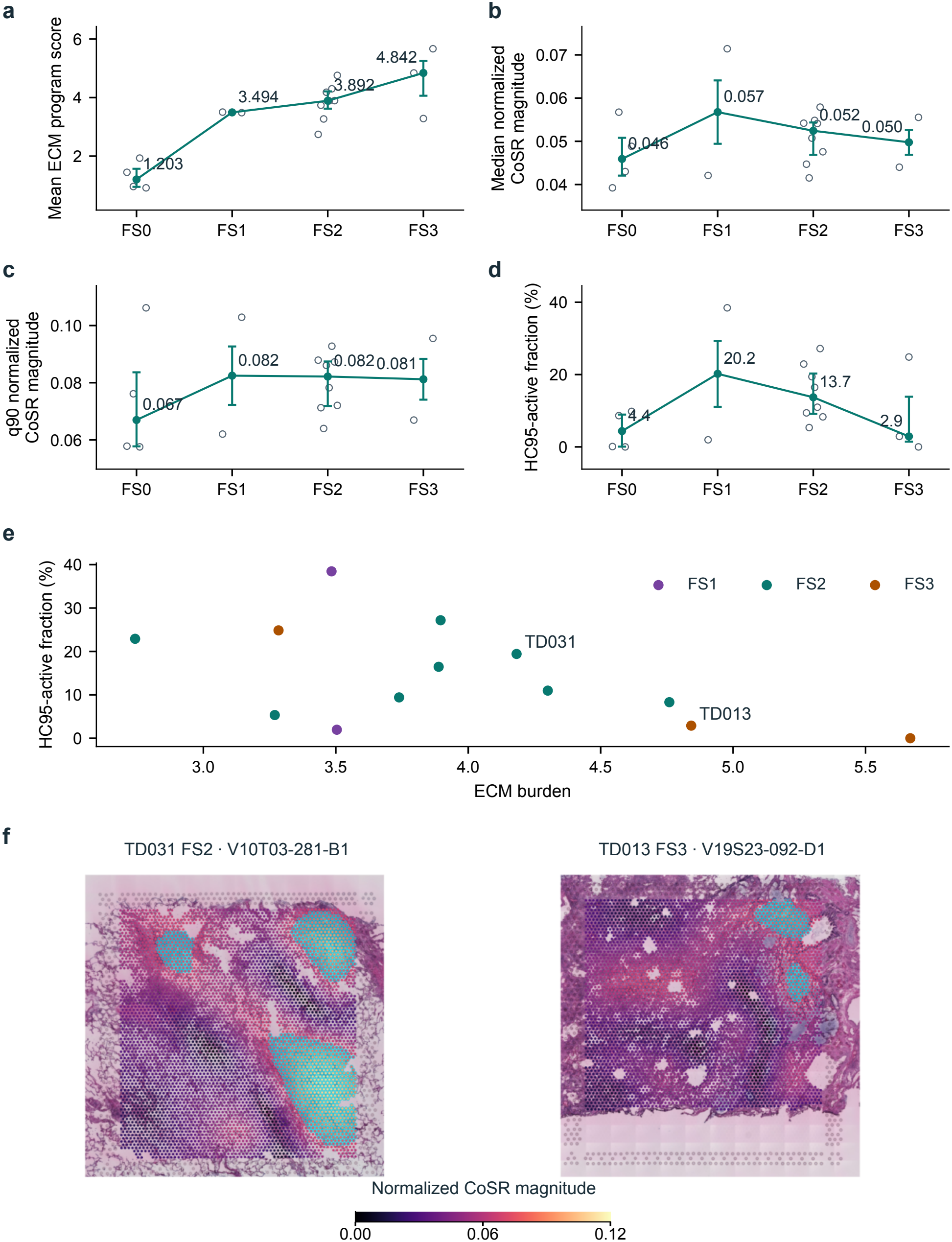
ECM burden and local spatial remodeling across fibrosis-score strata. ECM, extracellular matrix; q90, 90th percentile; HC95, healthy-control 95th-percentile threshold. FS0 is the healthy-control reference; FS1–FS3 are IPF strata. **(a)** ECM burden: unit-level medians of section-level mean ECM program scores. **(b,c)** Unit-level medians of section-level median and q90 normalized CoSR magnitude among reliable eligible spots (local *R*^2^ ≥ 0.10). **(d)** ECM HC95-active fraction, calculated per section over all eligible spots and then aggregated to units. In a–d, hollow points are biological units; connected teal points are group medians with interquartile ranges. For FS0–FS3, a/d include 4, 2, 8 and 3 units; b/c include 4, 2, 8 and 2 units. **(e)** ECM burden versus active fraction for IPF units, colored by FS. **(f)** Left: TD031 FS2 (V10T03-281-B1) and right: TD013 FS3 (V19S23-092-D1). Both maps color finite eligible-spot normalized CoSR magnitude using the same 0–0.12 scale; cyan outlines mark reliable ECM HC95-active spots. Thus continuous colors and active outlines encode different information. Tissue background: Franzén et al. [30].

**Figure 5.**
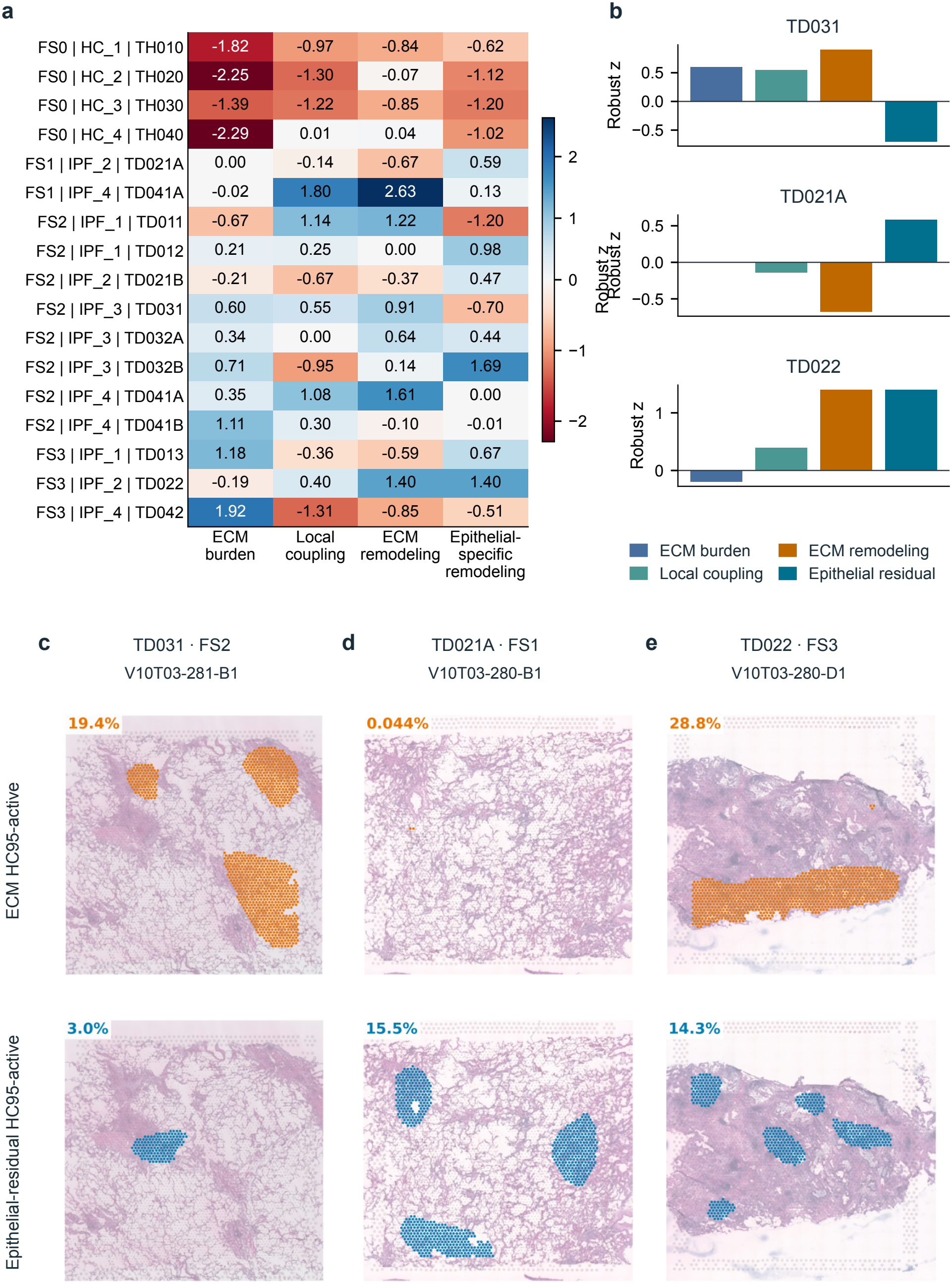
Contrasting combinations of expression burden, coupling and spatial remodeling. **(a)**. ECM denotes extracellular matrix, q90 the 90th percentile and HC95 the healthy-control 95th-percentile threshold. All 17 biological units, described by ECM burden, q90 local senescence–ECM coupling coefficient, ECM HC95-active fraction and epithelial-residual HC95-active fraction. Each column is robustly standardized across units: zero is its median, and positive values are above that median (Methods). **(b)** Measured, robustly standardized four-metric profiles of the selected IPF examples TD031, TD021A and TD022, in the same order as a. TD031 shows an ECM remodeling-dominant profile, TD021A an epithelial-specific profile and TD022 a mixed remodeling profile. **(c–e)** Corresponding section maps in three columns: TD031 FS2 (V10T03-281-B1), TD021A FS1 (V10T03-280-B1) and TD022 FS3 (V10T03-280-D1). Upper row: orange ECM HC95-active spots. Lower row: blue epithelial-residual HC95-active spots. Gray marks other eligible spots. Each color denotes membership in its threshold-defined set; paired maps share the same tissue coordinates. Percentages are active counts divided by all eligible spots in the displayed section, whereas a/b aggregate technical sections within biological units. Tissue background: Franzén et al. [30].

**Figure 6.**
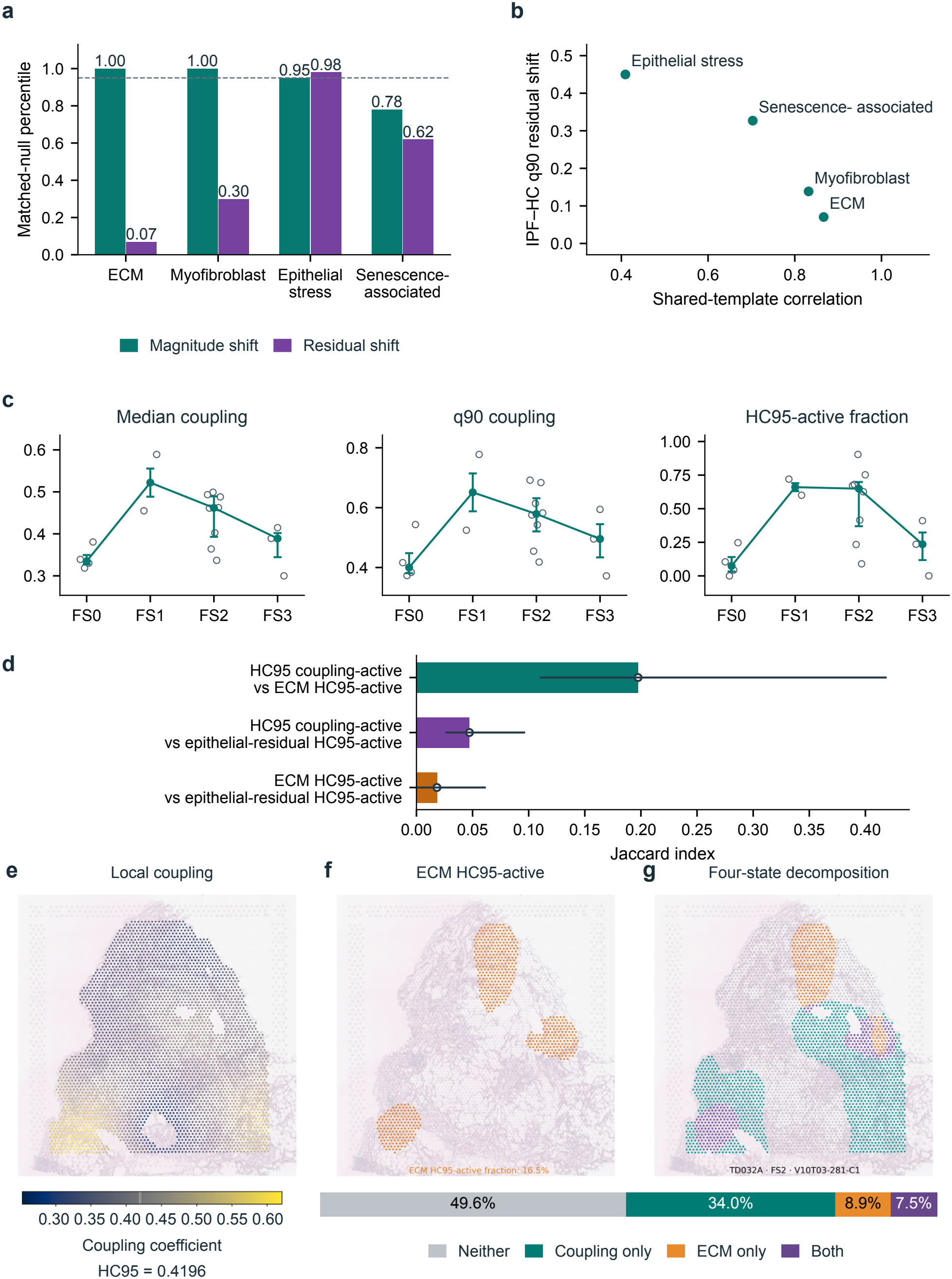
Matched-background specificity, shared patterns and local coupling. (a). IPF denotes idiopathic pulmonary fibrosis, HC healthy controls, q90 the 90th percentile and HC95 the healthy-control 95th-percentile threshold. Matched-null empirical percentiles for IPF–HC q90 shifts in normalized CoSR magnitude (teal) and program-specific CoSR residual (purple), against 100 random sets per program. The dashed 0.95 line marks an empirical-rank reference. **(b)** Median IPF shared-template Spearman correlation versus the actual IPF–HC q90 residual shift, one point per program. **(c)** Reliable local senescence–ECM coupling coefficient median, q90 and HC95 coupling-active fraction across FS strata. Group sizes were 4, 2, 8 and 3 biological units for FS0, FS1, FS2 and FS3, respectively. Faint points are biological units; connected teal points and bars show group medians and interquartile ranges. **(d)** IPF median Jaccard overlap for pairwise comparisons of HC95 coupling-active, ECM HC95-active and epithelial-residual HC95-active spots; bars and white points show medians, with interquartile ranges. From top to bottom, the three comparisons included 12, 13 and 13 evaluable IPF biological units, respectively. **(e–g)** The same H&E field of TD032A FS2 (V10T03-281-C1). e colors reliable local coupling coefficients on a continuous scale (coupling HC95 = 0.4196; 41.5% coupling-active); f highlights ECM HC95-active spots (16.5%) in orange over other eligible spots in gray; g partitions eligible spots into Neither (gray), coupling only (teal), ECM only (orange) and Both (purple). The integrated composition bar below f/g reports g’s four fractions with identical colors. Activity requires the corresponding reliable fit and metric-specific HC95 threshold. Tissue background: Franzén et al. [30].

### CoSR identifies gene-program-defined transition zones in mouse olfactory bulb

We used the public adult mouse olfactory bulb Visium dataset [27] to test whether CoSR highlights expression transitions in an organized tissue context [28, 29]. Six curated programs represented major neuronal, glial and vascular expression patterns. Expression-defined regions provided a reference for comparing CoSR in the domain interior (Core), the band spanning its margins (Boundary), and the surrounding region (Outside). We also compared high-CoSR and high-expression locations to distinguish spatial change from expression level.

Because gene-program domains were constructed from expression scores without using CoSR, a local spatial-slope representation was expected to concentrate near transition regions rather than uniformly across Core regions. If CoSR simply recapitulated program scores, CoSR-high spots should concentrate in expression-high Core regions; if instead it captured local spatial change, CoSR-high spots should be enriched near program-specific Boundaries. The representative Oligodendrocyte/myelin map supported the latter interpretation. The smoothed expression domain identified a coherent myelin-associated region, whereas elevated CoSR magnitude preferentially localized near the Boundary rather than uniformly filling the Core (Figure 2a–c). The Olfactory sensory-input program showed the same qualitative behavior, with elevated CoSR magnitude around molecular transition regions rather than simply tracking the highest expression region (Figure 2d–f).

Quantitative Boundary–Core comparisons supported this localization. For the Oligodendrocyte/myelin program, median CoSR magnitude was 1.451 in Boundary, compared with 1.035 in Core. For the Olfactory sensory-input program, median CoSR magnitude was 0.519 in Boundary, compared with 0.283 in Core. Across gene programs, Boundary bands generally showed higher CoSR magnitude than Core regions, indicating that CoSR preferentially highlights local transitions in expression programs (Figure 2g). Distance-to-Boundary summaries showed program-dependent changes in CoSR magnitude with distance from the expression-defined Boundary (Figure 2h). Finally, CoSR-high and expression-high spots were only partially overlapping. In the Oligodendrocyte/myelin program, 46.8% of CoSR-high spots were located in Boundary, compared with 7.6% of expression-high spots, and the Jaccard overlap between CoSR-high and expression-high spots was 0.082. In the Olfactory sensory-input program, 47.7% of CoSR-high spots were in Boundary, compared with 19.4% of expression-high spots. Four of the six programs had a greater Boundary fraction among CoSR-high than expression-high spots; Mitral/tufted-neuron and GABAergic-interneuron showed the reverse (Figure 2i). The complete six-program spatial maps show the expression-defined regions and CoSR fields underlying these program-dependent comparisons (Supplementary Fig. 1). This program dependence distinguishes enrichment relative to Core from the location of each program’s highest values. Together, Boundary enrichment, distance-dependent variation and the limited overlap with expression-high spots showed where CoSR was concentrated; we next tested whether the corresponding vectors also captured the direction and strength of local change using a separately fitted local gradient from the same field.

### CoSR vectors align with separately fitted local gradients from the same expression-derived field

The transition-zone analysis identified locations of spatial change. We next compared CoSR vectors with separately estimated gradients from the same expression field to assess whether the two approaches identified similar directions and ranked the strength of change similarly. Signed cosine similarity describes directional agreement; its absolute value measures axis alignment, with one indicating parallel or antiparallel vectors and zero indicating perpendicular vectors.

Representative vector overlays showed strong qualitative agreement. For the Oligodendrocyte/myelin program, the CoSR vector field and the separately fitted local gradient field followed similar orientations across molecular transition bands (Figure 3a). The same pattern was observed for the Olfactory sensory-input program (Figure 3b). These examples show that the local coordinate coefficients provide an interpretable direction of change, not only a scalar magnitude.

We quantified vector-axis alignment using absolute cosine similarity. Across gene programs, median absolute cosine similarity was consistently high, ranging from 0.979 for the Olfactory sensory-input program to 0.994 for the Oligodendrocyte/myelin program when all spots were considered (Figure 3c). Signed cosine similarities were positive at 94.9–98.8% of spots across programs, with distributions concentrated near one, supporting predominantly same-direction agreement as well as axis alignment (Supplementary Fig. 2). Increasing the CoSR local *R*^2^ cutoff retained vectors with higher median axis alignment (Figure 3d), associating model support with agreement between these two estimators of the same expression field.

CoSR magnitude was also associated with separately fitted local gradient magnitude. Spearman correlations between CoSR magnitude and gradient magnitude were 0.908 for the Oligodendrocyte/myelin program, 0.866 for the Olfactory sensory-input program, 0.948 for the GABAergic-interneuron program and 0.846 for the Astrocyte/glial program (Figure 3e). Together, the directional and magnitude comparisons support the interpretation of CoSR as a local spatial-slope representation in structured tissue and motivate its application to the relationship between ECM burden and local spatial change in human pulmonary fibrosis.

### ECM burden and focal spatial remodeling diverge across fibrosis strata

We next tested whether ECM burden and local spatial remodeling diverge in the pulmonary fibrosis cohort of Franzén et al., comprising 25 Visium sections summarized as 17 biological units [30]. ECM burden summarizes ECM program scores, whereas normalized CoSR magnitude describes local change strength on a standardized scale. Its median and upper-range q90 (90th percentile) summarize change intensity, and the HC95-active fraction describes the proportion of eligible tissue positions with reliable values above a healthy-reference threshold. Comparisons use biological-unit summaries across cross-sectional fibrosis-score strata FS0–FS3 (Figure 4a–d). These complementary measures allowed us to examine whether greater ECM burden coincides with stronger or more extensive local spatial change.

ECM burden behaved as expected for fibrotic tissue. ECM burden increased across fibrosis-score strata, with medians across units of 1.203, 3.494, 3.892 and 4.842 for FS0, FS1, FS2 and FS3, respectively (Figure 4a). In contrast, ECM normalized CoSR magnitude did not follow the same monotonic pattern. Median ECM normalized CoSR magnitude was highest in FS1 and modestly lower in higher-score strata, with group medians of 0.0459, 0.0568, 0.0524 and 0.0498 across FS0–FS3 (Figure 4b). The q90 of ECM normalized CoSR magnitude among reliable spots was higher in IPF than in FS0 but did not simply increase with fibrosis score (Figure 4c). These summaries indicate that ECM local spatial-change strength did not track ECM burden monotonically. The FS1 median represents two biological units and should not be interpreted as a uniform FS1 pattern.

The extent of ECM spatial change exceeding the healthy reference showed a clearer divergence. The ECM HC95-active fraction increased from 4.4% in FS0 to 20.2% in FS1, then decreased to 13.7% in FS2 and 2.9% in FS3 (Figure 4d). Thus, ECM burden was greatest in higher-score fibrotic strata, whereas the ECM HC95-active fraction was greatest in lower-to-intermediate fibrotic strata. Because the fibrosis-score strata are cross-sectional, these differences describe variation among tissue states rather than a temporal sequence. Tissue burden and local spatial remodeling therefore capture different aspects of fibrotic organization. The same pattern persisted when the data were summarized at the subject–fibrosis-stratum level (13 summaries; Methods). The separation between ECM burden and the ECM normalized CoSR magnitude and HC95-active-fraction summaries was preserved (supplementary subject-stage sensitivity analysis).

Each point combines ECM burden and HC95-active fraction for one IPF biological unit. Their joint distribution showed that greater burden did not necessarily coincide with a greater above-reference fraction (Figure 4e). TD031 showed localized ECM HC95-active regions, whereas TD013 combined higher unit-level ECM burden (4.842) with a lower active fraction (2.9%). Their representative sections, V10T03-281-B1 and V19S23-092-D1, contained 19.4% and 4.5% active eligible spots, respectively (Figure 4f). The continuous colors show local change strength, whereas the outlines identify above-reference reliable locations. Section-level fractions and unit-level summaries describe different levels of aggregation.

### CoSR resolves heterogeneous spatial remodeling configurations within fibrosis strata

The separation between ECM burden, change strength and active-region prevalence suggested that fibrosis-score strata leave additional tissue heterogeneity unresolved. We therefore examined four complementary axes: ECM burden, local senescence–ECM coupling, ECM remodeling and epithelial-specific remodeling (Figure 5a). These represent ECM burden, inter-program association, ECM spatial-change activity and epithelial-associated activity remaining after shared spatial patterns are accounted for, respectively. The epithelial axis was included to distinguish matrix-dominant from epithelial-associated or mixed configurations, given the role of epithelial injury and abnormal repair in IPF.

The heatmap compares relative values across units for each axis; its columns do not share an absolute measurement scale. The four-axis heatmap showed how expression burden, coupling, and the two spatial-change measures combined in each unit, revealing heterogeneity across and within fibrosis-score strata (Figure 5a). Positive standardized values indicate above-median values for the corresponding axis across the 17 biological units. Some tissues showed stronger ECM remodeling, others stronger epithelial-specific remodeling, and others high ECM burden with weak spatial remodeling. To examine how these contrasting profiles appeared within tissue sections, we compared paired ECM and epithelial-residual activity maps for three selected IPF units: TD031, TD021A and TD022. Their unit-level profiles showed ECM remodeling-dominant, epithelial-specific and mixed configurations, respectively (Figure 5b).

Representative spatial maps illustrated these combinations using separate binary calls for ECM and epithelial-residual activity. TD031 FS2 (V10T03-281-B1) showed an ECM remodeling-dominant pattern, with ECM and epithelial-residual HC95-active fractions of 19.4% and 3.0%, respectively (Figure 5c). TD021A FS1 (V10T03-280-B1) showed the opposite tendency, with corresponding fractions of 0.044% and 15.5% (Figure 5d). TD022 FS3 (V10T03-280-D1) illustrated mixed remodeling, with ECM and epithelial-residual active fractions of 28.8% and 14.3% in the same section (Figure 5e). These percentages describe the displayed sections; the profiles in a/b summarize their biological units.

These examples show how CoSR refines the interpretation of disease heterogeneity. Tissues with similar fibrosis scores can differ in the prevalence of ECM and epithelial-residual activity, while their expression burden adds a separate dimension. The four-axis profiles therefore connect section-level spatial patterns to tissue-level combinations of ECM burden, association and local spatial change.

### CoSR separates shared remodeling, program specificity and local coupling

We finally examined whether the CoSR patterns reflected expression-matched background variation, spatial structure shared among programs, or distinct local inter-program associations. Shared-template correlation describes a program’s resemblance to the common pattern of the other programs, while its program-specific CoSR residual captures variation remaining after that pattern and broad position effects are accounted for. These complementary measures distinguish shared from target-associated spatial change.

To compare spatial change within one program with association between programs, we examined local senescence–ECM coupling, following the inter-feature relationship perspective illustrated by STExplorer [26]. Coupling summarizes the local association between the two program scores, providing a distinct quantity to compare with ECM and epithelial-residual activity.

We compared the observed IPF–HC contrasts with those from matched random gene sets. The matched-null empirical percentile indicates where each real contrast lies in its background distribution; values near one indicate an upper-end contrast, not an adjusted significance level (Figure 6a; Supplementary Fig. 3). ECM and Myofibroblast had magnitude-shift percentiles of 1.00, but residual-shift percentiles of 0.07 and 0.30. Epithelial stress retained high ranks for both contrasts (0.95 and 0.98), while the senescence-associated program showed intermediate ranks (0.78 and 0.62).

The shared-template correlation measures resemblance to other programs, while the residual shift summarizes the IPF–HC difference remaining after adjustment for that template and low-order spatial terms. Together these quantities describe common and target-associated patterns (Figure 6b). ECM and Myofibroblast had high shared-template correlations (0.867 and 0.832) and smaller IPF–HC residual shifts (0.070 and 0.139). Epithelial stress had a lower shared-template correlation (0.409) and a larger residual shift (0.450), supporting a complementary epithelial-associated remodeling axis. The senescence-associated program was intermediate (correlation 0.703; residual shift 0.327).

Local senescence–ECM coupling added an association-based view. Median and q90 coefficients describe coupling strength, whereas the HC95-active fraction describes its above-reference extent; these summaries varied non-monotonically across FS strata (Figure 6c). Across IPF biological units, median Jaccard overlap, comparing the spatial intersection with the union of each pair of threshold-defined sets, was 0.197 for coupling-active versus ECM-active maps, 0.047 for coupling-active versus epithelial-residual-active maps and 0.018 for ECM-active versus epithelial-residual-active maps (Figure 6d). In TD032A (V10T03-281-C1), 41.5% of eligible spots were HC95 coupling-active and 16.5% were ECM HC95-active (Figure 6e,f). The four-state map comprised Neither (49.6%), coupling only (34.0%), ECM only (8.9%) and Both (7.5%) (Figure 6g). These patterns show partial overlap alongside substantial coupling-only and ECM-only regions. Together, these analyses distinguish local spatial change from shared program structure and local inter-program association.

## Discussion

These findings support treating local spatial change as a quantitative dimension of tissue organization alongside expression levels. Across the structured olfactory bulb and heterogeneous fibrotic lung, the locations and tissue-level patterns of strong spatial change were not fully described by program scores. The contribution of CoSR is to make this complementary dimension available as a local vector for a prespecified gene-expression or gene-program field, so that the strength and orientation of change can be studied jointly with the level of the signal. This broadens the focus of spatial interpretation from where a program has high scores to where neighboring tissue positions differ most strongly, without replacing the expression-level information that gives those differences their molecular context.

The olfactory bulb clarifies why this distinction is useful. An expression domain can contain both relatively uniform high-score regions and transitions between neighboring molecular environments; these locations need not have the same local spatial slopes. The boundary analyses therefore provide an interpretable context for the behavior of CoSR, rather than simply a second representation of the high-expression set. Program-dependent differences in boundary localization also argue against treating every high-CoSR region as a universal anatomical interface. Agreement with separately fitted gradients supports the internal consistency of the slope interpretation, but both estimates and the expression-defined regions originate from the same molecular measurements. These results establish a coherent numerical and spatial interpretation within this reference tissue; they do not independently identify histological boundaries or demonstrate a mechanism generating them.

In pulmonary fibrosis, the distinction has a different biological implication: a tissue’s molecular burden does not uniquely specify how that signal is organized locally. IPF contains heterogeneous matrix-rich regions, fibroblastic foci and abnormal epithelial environments [30–34]. A high ECM program score can occur in a broadly elevated field as well as in one containing sharper local contrasts. Joint interpretation of burden and CoSR can distinguish these configurations, helping explain why tissues within a fibrosis-score stratum need not share the same spatial organization. In this sense, CoSR complements a description of accumulated molecular burden with an expression-derived description of local spatial remodeling. The measured burden here is transcriptomic, however, rather than a direct measurement of deposited ECM protein, and spatial remodeling refers to differences across tissue positions rather than an observed rate of change over time. The cross-sectional data therefore support comparison of tissue states, not a sequence of fibrosis progression.

The specificity and coupling analyses further qualify the information supplied by this dimension. The contrast between shared matrix-associated patterns and epithelial-associated residual variation is consistent with the heterogeneous stromal and abnormal epithelial environments described in IPF [35–38]. It does not imply that every curated program has independent spatial specificity: matched-background support differed among programs, and residuals remain conditional on the chosen template and geometry model. Likewise, partial overlap between coupling-active and CoSR-active regions indicates that local association between programs and spatial change within one program describe different aspects of the same tissue. This connects CoSR to local-gradient research such as LSGI and to the inter-feature GWR perspective of STExplorer [4, 26]. The present contribution is the joint use of a predefined field’s local coordinate slopes and its expression levels for tissue interpretation; these analyses do not establish comparative performance superiority over other gradient estimators.

This joint view suggests a transferable way to formulate spatial questions. Regions with similar expression levels can be compared for differences in local change strength; program-rich domains can be examined for whether their strongest transitions occupy a restricted interface; and inter-program coupling can be assessed together with the spatial variation of each constituent field. Such comparisons can ask whether conventional tissue categories conceal distinct molecular configurations without requiring CoSR to serve as a new categorical label. Applying the framework in other tissues would require selecting biologically relevant fields and a spatial scale appropriate to the question. The opportunity is to use the additional dimension to guide spatial comparisons and subsequent biological investigation, rather than to infer function from a high CoSR value alone.

Three considerations delimit these interpretations. First, CoSR inherits the effects of normalization, program definition, detection and cell mixtures in the measured expression field; Visium spots cannot resolve whether signals arise within the same cells or in adjacent populations. Second, bandwidth, coordinate scaling and the local linear approximation determine the scale and orientation of the estimated change. Third, the small lung cohort includes multiple tissue units from some donors, and independent pathology correspondence was not established. Independent cohorts, evaluation across neighborhood scales and registration to expert histology or spatial protein measurements would test which configurations recur and what biological structures they represent. Within these limits, CoSR provides an operational framework for studying local molecular change alongside expression levels, extending the spatial questions that can be asked of the same transcriptomic measurements.

## Methods

### Study design and datasets

The study reanalyzed public Visium data from mouse olfactory bulb and human pulmonary fibrosis. The mouse analysis examined expression-defined regions and same-field gradient agreement, while the lung analysis compared program-score, spatial-change and inter-program association measures. Spots were treated as spatial observations within sections; technical sections were aggregated for tissue-level summaries rather than treated as independent biological replicates [39].

The mouse olfactory bulb analysis used the public 10x Genomics adult mouse olfactory bulb Visium dataset [27]. After preprocessing, 1,185 tissue spots were retained. Only Visium spots designated as in-tissue during preprocessing were retained for analysis and spatial visualization. The retained expression matrix contained 19,332 nonzero genes, with a median of 16,029 UMIs per spot and a median of 4,790 detected genes per spot. Tissue spots were matched to spatial coordinates and to the low-resolution H&E image supplied with the Visium output. This dataset was used because its organized laminar and domain-like molecular structure provides an interpretable setting for testing whether CoSR localizes to gene-program-defined transition zones [28, 29]. Accordingly, the mouse dataset served as a geometrically organized reference rather than a disease model, enabling transition-zone enrichment, Distance to Boundary behavior and vector alignment to be evaluated before application to the more heterogeneous disease cohort.

The pulmonary fibrosis analysis used the human lung Visium cohort reported by Franzén et al. [30]. The processed dataset comprised 25 sections from four healthy-control and four IPF donors, with expression matrices, tissue positions, H&E images and metadata linking sections to subjects, tissue aliases, fibrosis scores and technical replicates. Across the 25 lung sections, the processed dataset contained 101,907 tissue spots, with a median of 4,131 spots per section (range, 2,892–4,882). Six healthy-control sections contributed 25,199 spots, and 19 IPF sections contributed 76,708 spots. Sections were summarized as 17 biological units for the primary analysis. FS0 denoted healthy-control tissue and FS1– FS3 the supplied IPF fibrosis-score strata. Scores were used as cross-sectional tissue labels. Original tissue collection and experimental procedures are described in the source study; the present analyses used its released data.

### Ethics statement

This secondary analysis used publicly released data from anonymized human lung samples and a mouse olfactory bulb dataset. The present study involved no new participant recruitment, tissue collection or animal experiments. For the original human study, sample collection was approved by the Human Research Ethics Committee in Gothenburg for idiopathic pulmonary fibrosis (1026-15) and in Lund for healthy controls (Dnr 2016/317). The source study reports written informed consent [30]. The mouse tissue dataset was released by 10x Genomics [27].

### Expression preprocessing and program scoring

For each section, tissue spots were retained from Space Ranger spatial-position files and matched to the filtered feature-barcode matrix. Tissue flags, full-resolution image coordinates and image scale factors followed the Space Ranger output conventions [40]. Genes with no detected counts in the retained spots were excluded from downstream scoring. Expression values were transformed to log-normalized expression before gene-program scoring. Program scores were computed after matching gene symbols in each curated program to genes detected in the retained expression matrix. Missing genes were ignored, and programs with insufficient detected genes were excluded from the corresponding analysis.

Mouse olfactory bulb gene programs were curated to represent major molecular and cellular programs, including the Oligodendrocyte/myelin, Olfactory sensory-input, Mitral/tufted-neuron, GABAergic-interneuron, Endothelial/vascular and Astrocyte/glial programs. Their cellular interpretations were supported by olfactory-bulb and nervous-system transcriptomic atlases [41, 42]; the sensory-input interpretation was additionally supported by olfactory mapping studies [28, 29]. For lung fibrosis, we used curated gene programs representing extracellular matrix (ECM), fibrotic niche, senescence-associated program, TGF-*β*-response, EMT, myofibroblast, AT2, endothelial, macrophage and epithelial stress biology. Two program-score conventions were used and are kept distinct. For the mouse olfactory bulb programs, at least two case-sensitively matched genes were required, genes with nonfinite or zero across-spot standard deviation were excluded, and the mouse olfactory bulb program score is the mean of the gene-wise z-score of log1p(CPM) across the remaining genes (genes standardized across spots, then averaged within program). For the lung programs, the lung program score is the mean log1p(CPM) across case-insensitively matched genes in the section-specific filtered matrix, without gene-wise standardization, and at least three matched genes were required. The term “program score” refers to the corresponding dataset-specific convention throughout.

The curated ECM-associated gene program was used as the primary fibrosis-remodeling axis because matrix production, collagen remodeling and fibroblast-associated ECM deposition are central features of IPF [33, 43]. Here, “ECM program” refers to the curated ECM-associated gene set used in this analysis. An internally curated 22-gene senescence-associated program was used to summarize senescence-related transcriptional features, motivated by studies of senescence in lung fibrosis and the senescence-associated secretory phenotype [44, 45]; the body text uses the term “senescence-associated program,” and the identifier SenMayo is retained only as an internal code label in the analysis scripts and is not intended to reproduce the published signature described by Saul et al. [46]. The epithelial stress program was used to summarize injury- and abnormal-repair-associated epithelial expression, supported by studies of aberrant and transitional epithelial states [36–38]. ECM, fibrotic-niche and myofibroblast interpretations were supported by studies of matrix-producing and profibrotic lung populations [30, 33, 35, 43]. AT2 and endothelial interpretations were supported by lung cell atlases [35, 47], and macrophage interpretation by lung and profibrotic-macrophage studies [47, 48]. TGF-*β*-response and EMT were included as internally assembled fibrosis-related expression programs rather than externally validated pathway-activity assays [32, 35]. The gene programs were internally curated for this study; their membership defines the molecular fields evaluated here. Complete gene-set definitions, code provenance, biological-support references and scoring annotations are provided in Supplementary Data 1 (program gene sets) and Supplementary Data 2 (program summary). These references support biological interpretation, not direct import or validation of the exact implemented gene combinations. Section-specific detected-gene counts and the genes entering each lung program score are provided in Supplementary Data 3 (program detection by section) and the accompanying program-used-genes-by-section source-data table. Supplementary Data 4 provides the terminology, definitions and calculation rules used in the revised figures.

### CoSR estimation

Spatial observations were registered to their corresponding H&E images using the full-resolution spot coordinates. For each section, the horizontal image coordinate and the negated vertical image coordinate defined a rightward- and upward-positive tissue coordinate system. PCA was applied to these two-dimensional spot positions, not to the expression matrix. The coordinate columns were centered at their section-wise means and rotated onto the two orthogonal principal axes without scaling the original image-coordinate columns before PCA. PC1 and PC2 therefore describe the major and minor directions of variation in the observed tissue coordinates. Each set of PC scores was then centered and divided by its own sample standard deviation to obtain the model coordinates *u*_tissue_ and *v*_tissue_. This transformation aligns the local model with the spatial geometry of the section and puts its two predictors on standardized scales; distances in this coordinate system are not physical distances. In the mouse olfactory bulb coordinate construction, the signs of PC1 and PC2 were adjusted relative to the horizontal and vertical H&E coordinates, respectively.

The lung workflow retained the PCA signs returned for each section. Local models were fitted in these standardized coordinates, whereas tissue maps were displayed in the H&E image coordinates.

For each gene-expression or expression-derived program-score field, a spatially weighted local model was fitted around each focal location *s*,

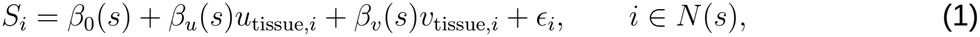

where *S*_*i*_ is the expression value or program score at neighboring spot *i, N* (*s*) is the local neighborhood, and *u*_tissue,*i*_ and *v*_tissue,*i*_ are the standardized tissue coordinates. Distance weights were

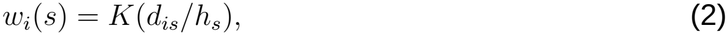

where *d*_*is*_ is the distance from observation *i* to focal location *s, h*_*s*_ is the adaptive bandwidth and *K* is the spatial kernel. This follows the local spatial-regression framework of GWR [21–23]. The fitted coordinate coefficients define the CoSR vector,

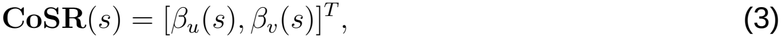

and its magnitude,

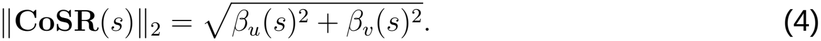

In mouse olfactory bulb, each focal fit used the nearest *k* = min(*n*, max(30, ⌈0.05*n*⌉)) observations at the main scale, including the focal spot; Gaussian weights used the distance to the furthest selected observation as their scale. Fits at other adaptive fractions used the same rule. The lung analysis used the gwr function in spgwr with an adaptive bandwidth of adapt = 0.05 [49]. Mouse olfactory bulb analyses evaluated adaptive bandwidths of 0.03, 0.05, 0.075 and 0.10, with 0.05 used for the main figures. Local fits required sufficient finite observations and nonzero local program-score variation. The local model produced coordinate coefficients, fitted values and local support summaries for each focal spot. Adaptive bandwidths use a fraction of available observations to determine the local distance scale rather than specifying a fixed physical radius [22, 24]. In the lung spgwr implementation, Gaussian weighting does not impose a hard zero-weight cutoff at this distance scale; the mouse implementation instead explicitly limits the fitted neighborhood to its selected nearest observations. The common primary fraction of 0.05 specified the same relative-neighborhood scale for the main lung and mouse analyses; it did not impose equal physical radii across sections or establish an optimal bandwidth. The trade-off between spatial detail and smoothing motivated the alternative-bandwidth analyses. Alternative bandwidths were examined to assess sensitivity to neighborhood scale in the mouse analysis; neighboring lung bandwidths were evaluated in the program-specificity analysis.

Local model support was summarized by a weighted coefficient of determination. For focal spot *s*, with weights *w*_*i*_(*s*), weighted mean 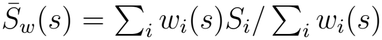, and the fitted values specified below, the statistic is

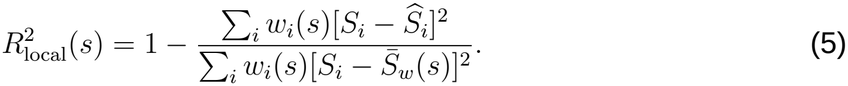

The two implementations differ in the fitted values and support used in equation (5). In mouse olfactory bulb, *Ŝ*_*i*_ is the prediction for neighbor *i* from the local plane fitted at focal spot *s*, and the sums use its selected finite, positively weighted neighbors. In lung, the reported value is the spgwr output: the weighted residual for each observation uses that observation’s own GWR fitted value, with weights centered at *s*. Thus, the values are implementation-specific summaries rather than identical calculations. A zero or nonfinite weighted total variation in the mouse calculation yielded a missing value. Local *R*^2^ was considered separately from CoSR magnitude. The lung primary summaries used *R*^2^ ≥ 0.10 to restrict analysis to locations with some model support, and alternative cutoffs assessed sensitivity of the summaries and spatial coverage to this choice.

### Mouse olfactory bulb analyses

For each mouse olfactory bulb program, CoSR was fitted to the unsmoothed program score. A separate smoothed score was used to define contiguous expression regions and to construct the reference gradient. At each spot, smoothing took the unweighted mean over the focal spot and its 17 nearest neighbors in standardized (*u*_tissue_, *v*_tissue_) coordinates, omitting missing scores. The 18-observation average reduced isolated spot-level fluctuations for regional delineation and reference-gradient estimation; the response used to fit CoSR was not pre-smoothed. The neighborhood size was an implementation choice that set the smoothing scale. The high-expression domain comprised scores at or above the program’s 70th percentile, selecting the upper 30% as an operational within-program expression region rather than an annotated anatomical compartment. Using eight nearest neighbors excluding the focal spot, Core required domain membership and at least seven domain neighbors. Boundary combined domain spots with at least two non-domain neighbors and non-domain spots with at least two domain neighbors. Outside comprised non-domain spots with at most one domain neighbor. The eight-neighbor rules used local agreement in domain membership to distinguish interior from margins: at least seven domain neighbors denoted an interior location, whereas at least two opposite-class neighbors denoted a margin on either side. These rules were applied separately to each program using valid scores and coordinates and defined expression-based regions, not independently established histological boundaries.

To relate spatial change to expression-defined regions, spot-level CoSR magnitude was summarized in Boundary and Core. Distance to Boundary was the minimum Euclidean distance to a Boundary spot in standardized tissue coordinates, and was zero for Boundary spots. Finite spot pairs were divided into six approximately equal-count distance bins, and mean distance and mean CoSR magnitude were calculated within each bin. CoSR-high and expression-high sets were defined separately using the corresponding program-specific 80th percentile of CoSR magnitude and smoothed program score; ties were retained. Applying the same relative cutoff to both fields allowed their spatial distributions to be compared without treating their numerical scales as equivalent. For each set, the Boundary fraction was its number of Boundary spots divided by its total number of selected spots.

The reference-gradient estimator used the smoothed program score defined above. For each focal observation *s*, a separate local plane was fitted to the smoothed score using the 30 nearest observations, including *s*, in the same standardized coordinates. This followed the local weighted-fitting principle [50], with a study-specific 30-observation neighborhood defining the scale over which a local slope was estimated. With *h*_*s*_ equal to the maximum selected distance, weights were *w*_*i*_(*s*) = exp[−0.5(*d*_*is*_*/h*_*s*_)^2^], without explicit weight normalization; all weights were set to one if *h*_*s*_ was zero or nonfinite. Weighted least squares with an intercept fitted

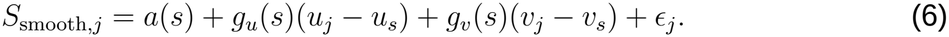

The local-plane model in equation (6) required at least eight observations with finite scores, coordinate offsets and finite positive weights; failed fits yielded missing estimates. This eight-observation minimum was an implementation safeguard against fitting a three-coefficient plane from too few valid observations, not a guarantee of model adequacy. Spots near the tissue margin used the same neighborhood rule. This estimator was fitted separately from the GWR CoSR coefficients and did not use *β*_*u*_ or *β*_*v*_ as inputs. The stored gradient was **g**(*s*) = [*g*_*u*_(*s*), *g*_*v*_(*s*)]^T^, with magnitude 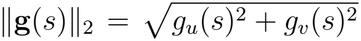; no post-fit normalization was applied to these components or magnitudes.

The CoSR vector **c** and reference gradient **g** were compared in the common standardized tissue-coordinate frame. Signed cosine similarity, (**c** · **g**)*/*(∥**c**∥_2_∥**g**∥_2_), summarized directional agreement; its absolute value summarized axis alignment. Zero or nonfinite norms yielded missing values, and finite cosine values were constrained to [−1, 1]. Signed-cosine distributions and the fraction of positive values were evaluated over finite pairs. Median absolute cosine was calculated over all finite pairs and after applying each minimum CoSR local-*R*^2^ cutoff of 0.05, 0.10, 0.15 and 0.20; the reference-gradient local *R*^2^ was not used as a filter. Within each program, magnitudes were compared using Spearman rank correlation over complete finite pairs, without additional magnitude scaling. For distributional visualization, Gaussian kernel densities used Scott bandwidth and reflection at the interval boundaries [51, 52]; ordinary least-squares lines and conventional 95% confidence intervals for their mean fitted responses were used as visual guides and do not account for spatial dependence.

For H&E overlays, vectors were transformed from standardized tissue coordinates to the image display frame as **g**_HE_ = *R* diag(1*/s*_*u*_, 1*/s*_*v*_)**g**_*uv*_, with the sign-adjusted PCA rotation *R* and PC-score standard deviations *s*_*u*_, *s*_*v*_. Nonzero transformed vectors were scaled to a common display length; zero vectors remained zero. Candidate locations required finite vector components, CoSR magnitude at or above its program-specific 80th percentile, and CoSR local *R*^2^ ≥ 0.10. For each displayed program, the 100-by-100-low-resolution-pixel field containing the most eligible spots was selected, with ties resolved in saved row order. Within it, locations were thinned in saved row order to a minimum separation of 12 pixels, and both vector types were displayed at the same locations.

### Pulmonary fibrosis analyses

For the lung analysis, the raw CoSR slopes from equation (4) were expressed as a normalized CoSR magnitude, defined by the following traceable conversion. CoSR slopes are first estimated in section-standardized PCA tissue coordinates, then transformed into the Visium hexagonal spot-grid coordinate system (adjacent-spot distance equal to one distance unit), expressed as a magnitude, and divided by the standard deviation of the same program score within that section. The resulting normalized CoSR magnitude is therefore a program-score standard-deviation change per adjacent-spot distance. Specifically, grid coordinates were *x* = array_col*/*2 and 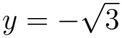 array_row*/*2. If the fitted affine coordinate map is (*u, v*)^*T*^ = *M* (*x, y*)^*T*^ + *a*, the grid-space slope is *M* ^*T*^ (*β*_*u*_, *β*_*v*_)^*T*^. Its length divided by the section/program score standard deviation is the normalized magnitude, used for downstream comparisons.

Spot-level maps were summarized at biological-unit level. A biological unit was defined by the combination of subject alias, tissue alias and fibrosis-score stratum, evaluated separately within each condition and program; technical sections sharing this key were collapsed by the unweighted median of each section-level metric before stage comparisons. The analysis levels are: a spot is one capture location; a section is one Visium library; a biological unit is a subject/tissue-alias/stratum combination; and a subject-stage sensitivity unit takes the unweighted median of each metric across biological units sharing a subject and FS stratum. Eligible spots were those belonging to connected tissue components large enough to support the adaptive local neighborhood. Connected components were defined on the Visium six-neighbor array graph. A spot was eligible when its component contained at least ⌈0.05 *n*⌉ + 1 spots, where *n* is the number of reference spots for the section. A reliable spot was an eligible spot with finite program score, finite normalized CoSR magnitude, finite local *R*^2^, and local *R*^2^ ≥ 0.10.

Within each section, ECM burden was the mean finite ECM program score across eligible spots. The median and 90th percentile of normalized CoSR magnitude summarized change strength among reliable spots. The HC95-active fraction was the number of reliable eligible spots exceeding the program-specific healthy-reference threshold divided by all eligible spots, including those not meeting the reliability filter. Section-level summaries were computed before technical sections were combined within each biological unit.

Stage summaries were calculated as medians and interquartile ranges of biological-unit values, with missing values excluded separately for each metric. A section with no reliable spots did not contribute a median or 90th-percentile CoSR estimate; a missing estimate was not replaced by zero. Subject–fibrosis-stratum summaries provided a complementary analysis of units contributed by the same subject. The section-to-unit mapping and values are provided in the accompanying source-data tables.

Healthy-control-referenced thresholds were calibrated separately for each program and metric. For normalized CoSR magnitude, the 95th percentile was calculated among finite reliable eligible spots in each FS0 section. Section thresholds were then combined by their median within each healthy biological unit, followed by the median across healthy units. This final cutoff is the HC95 threshold. The 0.95 quantile specified an upper-tail healthy reference, while the nested medians limited domination of the reference by units contributing more technical sections. This was an operational calibration rather than a 95% confidence interval, a significance threshold or a claim of 95% diagnostic specificity. Alternative reference quantiles of 0.90 and 0.975 were specified for sensitivity analysis to examine dependence on the reference-tail cutoff. A reliable eligible spot was HC95-active when its value was strictly greater than that cutoff. Because the cutoff is calibrated from healthy tissue and then applied to every evaluated section, the fraction above it is determined by each section’s values rather than fixed at 5%. Continuous magnitudes and active fractions therefore summarize the strength and spatial prevalence of above-reference change, respectively.

To distinguish epithelial-associated remodeling from shared fibrotic remodeling, epithelial-specific remodeling was summarized from an epithelial-specific CoSR residual. It measures the difference between observed and regression-fitted standardized magnitude. The epithelial stress normalized CoSR magnitude was first robustly standardized within each section; the leave-one-program-out shared template was constructed as the median robustly standardized normalized CoSR magnitude across the other programs; and the target robustly standardized normalized CoSR magnitude was then regressed on that template and a low-order spatial geometry term,

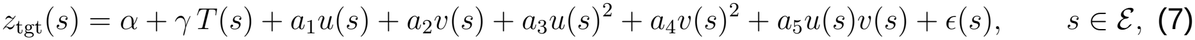

where ℰ is the set of eligible spots with finite predictors, *T* (*s*) is the leave-one-program-out shared template and *u*(*s*), *v*(*s*) are the section-standardized tissue coordinates. The epithelial-specific CoSR residual is the fitted regression residual of equation (7).

Robust standardization in the shared-template and residual analyses used

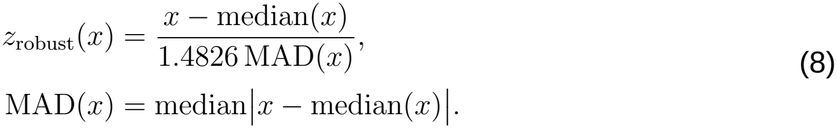

In equation (8), MAD is the unscaled median absolute deviation; the factor 1.4826 provides the conventional normal-consistent scale correction [53]. Median/MAD scaling reduces the influence of extreme values on location and spread without implying that the standardized observations are normally distributed. The shared-template inputs were standardized over finite values within each section in the template-generation step. Target responses for the geometry-adjusted residual models were standardized over finite eligible spots. At least three finite values were required; if the robust spread was nonfinite or below 10^*−*12^, the standard deviation was used, and if both spreads degenerated, valid standardized values were set to zero. Residual fitting required at least 30 eligible spots with finite response and predictors.

Epithelial-specific activity was defined from the epithelial-stress residual after adjustment for the other-program template and tissue geometry. Its HC95 threshold was calibrated from reliable eligible epithelial residuals in healthy sections using the same section-quantile, unit-median and healthy-unit-median hierarchy as the CoSR magnitude threshold. Active spots were eligible, had a reliable epithelial CoSR fit and finite residual, and exceeded that threshold. The section-level fraction used all eligible spots as its denominator.

Each lung biological unit was characterized by four measures: ECM burden, the q90 local senescence–ECM coupling coefficient, the ECM HC95-active fraction, and the epithelial-residual HC95-active fraction. These measures describe expression burden, local inter-program association, and the spatial prevalence of ECM and epithelial-specific activity, respectively. Each measure was robustly standardized across biological units using equation (8), allowing their relative levels to be considered jointly.

Selected IPF units were used to illustrate contrasting combinations of ECM and epithelial-specific activity in paired spatial maps. The examples included ECM remodeling-dominant, epithelial-specific and mixed configurations. These descriptions summarize the displayed combinations of measured features; they do not define discrete biological classes. The biological-unit summaries included all evaluable units and were not restricted to the illustrated examples.

### Specificity and local-coupling analyses

For each real program, 100 random gene sets matched its size and gene-level mean expression, variability and detection fraction. Expression-matched control genes have precedent in transcriptomic signature analysis [54]; matching variability and detection fraction and applying the downstream CoSR workflow were study-specific extensions. Curated-program genes and common technical gene categories were excluded from the pool. Real and random sets were evaluated for CoSR and geometry-adjusted residuals using the real target’s fixed reliable evaluation mask. Random-set slopes were computed using a fast matrix implementation that truncates the distant Gaussian tail, unlike the full Gaussian weighting in the primary spgwr fit. Comparison with stored primary results was performed for two sections and four programs; the median spot-wise Spearman correlation was 0.999970 and the median relative q90 error was 0.000772. This validation does not establish agreement for every random set or section. Within each section, q90 values were calculated on finite evaluated spots, then combined by their median within biological units. The group contrast was the median IPF unit value minus the median healthy-control unit value. The empirical percentile was the number of finite random-set contrasts no greater than the real contrast divided by the number of finite random contrasts. The resulting ranks describe the observed magnitude and residual contrasts relative to their matched backgrounds (Supplementary Fig. 3).

For each target program, a leave-one-program-out shared template was the spot-wise median of the other programs’ within-section robustly standardized normalized magnitudes. Target residuals were obtained from equation (7), with the shared template and spatial-position terms as predictors. Shared-template similarity was assessed by section-level Spearman correlation on the analysis mask, followed by medians across technical sections within units and across evaluable IPF units. To summarize residual differences, q90 values were computed within sections, combined by the median within units, and compared as the difference between the IPF and healthy-control group medians.

Local senescence–ECM coupling was analyzed separately from the single-program normalized CoSR magnitude analysis. Within each section, the senescence-associated and ECM program scores were standardized, and the local model

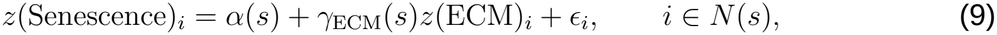

was fitted using the same distance-weighted local-model logic, with an explicitly specified Gaussian weighting. The response was the standardized senescence-associated program score, the predictor was the standardized ECM program score, and *γ*_ECM_(*s*) was the local senescence–ECM coupling coefficient. It represents the expected change in the standardized senescence-associated program score per one-standard-deviation increase in ECM within the local neighborhood, describing local association rather than causation. Reliable coupling required local *R*^2^ ≥ 0.10. A healthy-control-referenced HC95 coupling threshold was derived from FS0 tissues (single senescence–ECM model, not per-program), giving an HC95 coupling threshold value of 0.4196 on the local senescence–ECM coupling coefficient. This coupling analysis was included to compare CoSR with a local relationship model of the type used in STExplorer [26]. Because both variables were standardized within section, the local coefficient is interpretable on a common standardized scale and can be compared across spots and sections after reliability filtering.

Spatial overlap was computed within each section using the Jaccard index: the number of spots active in both sets divided by the number active in either set. An empty union yielded a missing value. Section-level indices were summarized by the median within biological units. For paired activity maps, eligible spots were assigned to neither, the first set only, the second set only, or both; each fraction used all eligible spots as its denominator.

### Statistical Analyses

Local *R*^2^ was used to define reliable local estimates and to evaluate sensitivity of CoSR summaries to model support. The primary reliable threshold was local *R*^2^ ≥ 0.10. Sensitivity summaries were generated for thresholds including 0.05, 0.10, 0.15 and 0.20. Mouse olfactory bulb analyses additionally assessed bandwidth sensitivity. These analyses assessed the sensitivity of spatial-change summaries to model support and neighborhood scale.

Unless otherwise specified, continuous stage-level values were summarized as medians across biological units. Between-unit dispersion in the main lung summary panels was represented by interquartile ranges. Spot-level maps describe spatial localization; lung group summaries use biological-unit values. Multiple units may come from the same donor, and subject–fibrosis-stratum summaries provide a complementary sensitivity analysis. Empirical percentiles from the matched random gene-set comparison were interpreted as null-ranking summaries rather than formal adjusted *P* values. Correlations were summarized using Spearman rank correlation when monotonic association rather than linear calibration was the primary question. Percentages were rounded to the precision shown in the corresponding figure panels. Analyses were implemented in R using packages including Matrix, ggplot2, dplyr, tibble, readr, png, jsonlite, viridis, sp and spgwr [49].

## Supporting information

Supplementary Data 1 - Gene sets

Supplementary Data 2 - Program summary

Supplementary Data 3 - Program detection

Supplementary Data 4 - Terminology

Supplementary Data 5 - Genes by section

Supplementary Data 6 - Section-to-unit mapping

Supplementary Data 7 - Cohort composition

Supplementary Data 8 - Subject-level remodeling

Supplementary Data 9 - Subject-level coupling

Supplementary Data 10 - Four measures by subject

## Data availability

The mouse Visium expression matrix, spatial coordinates and histology image are available from the 10x Genomics Adult Mouse Olfactory Bulb dataset [27]. The processed human lung Visium data and section metadata are available from BioStudies under accession S-BSST1410 [30]. BioStudies lists this human dataset under CC0. The deposited files include the section-level Space Ranger outputs (hs_visium_spaceranger_output.zip) and sample metadata (hs_visium_metadata.tsv). Derived tables and figure inputs are available in the CoSR v1.0 repository archive. Supplementary Data 1–4 contain Tables S1–S4. Supplementary Data 5 lists genes used per lung section and program. Supplementary Data 6 and 7 give the section-to-unit mapping and cohort counts. Supplementary Data 8–10 contain subject-by-fibrosis-stratum summaries of remodeling, coupling and the four measures used to characterize lung units.

## Code availability

The analysis scripts, figure source files and publication layouts are available in the CoSR v1.0 release. The repository README describes how to run the mouse and lung analyses and regenerate the figures. The code may be used, modified and redistributed for non-commercial research under the terms of the repository license.

## Acknowledgements

The authors gratefully acknowledge financial support from the three projects listed in the Funding section.

## Author contributions

Shaopeng Huang conducted the computational experiments and wrote the original draft. Pei Nie conceived the study. Pei Nie and Shunheng Zhou supervised the research and revised the manuscript.

