## Supplementary Information for "CoSR complements expression maps with local spatial-change estimates in spatial transcriptomics"


#### Supplementary Figure 1. Complete spatial maps of six mouse olfactory bulb programs.

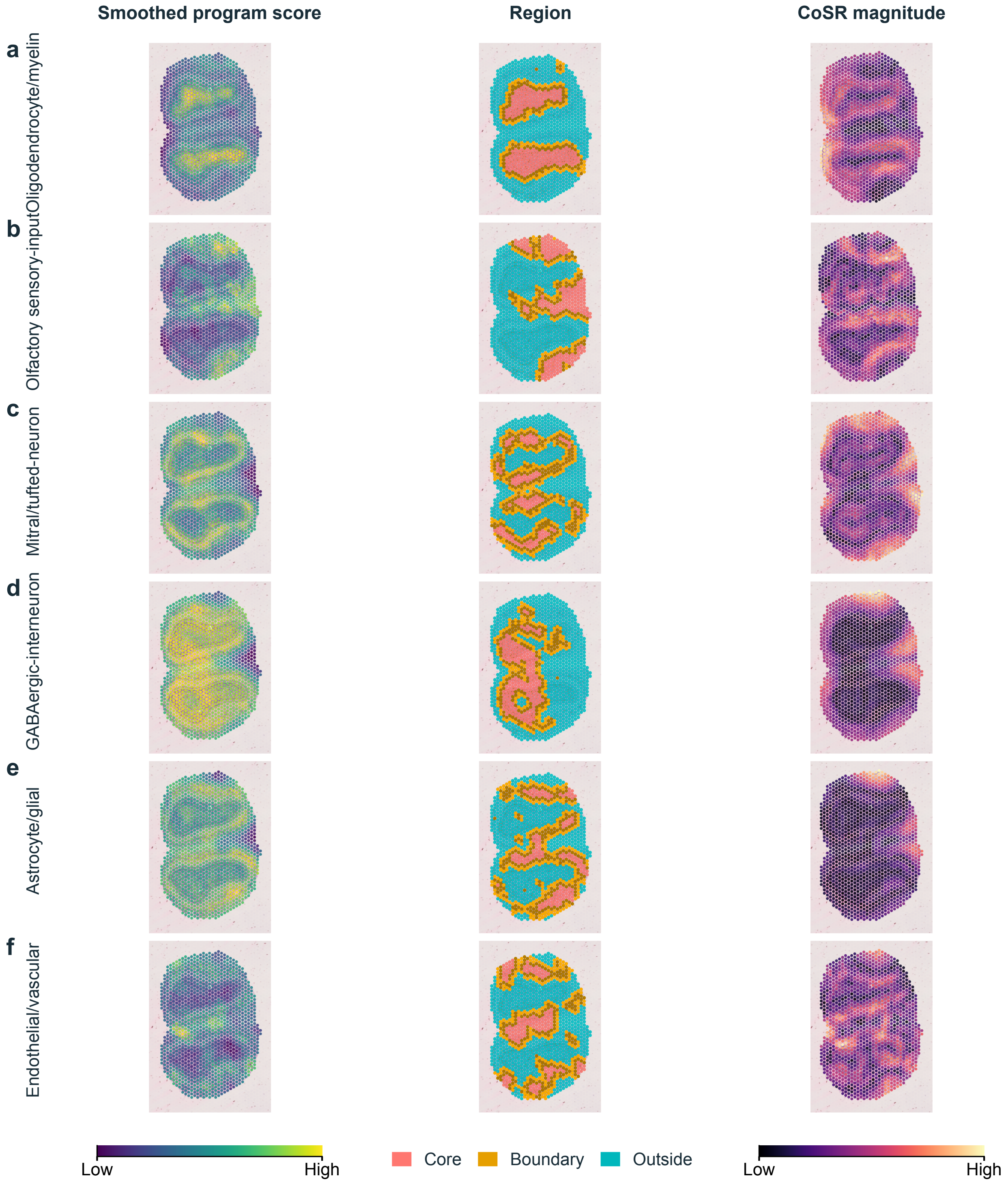



Rows a–f show Oligodendrocyte/myelin, Olfactory sensory-input, Mitral/tufted-neuron, GABAergic-interneuron, Astrocyte/glial and Endothelial/vascular. Columns show smoothed program score, expression-defined regions and CoSR magnitude at adaptive bandwidth 0.05. Core is coral, Boundary orange and Outside cyan. Boundary merges the inner and outer margins of the high-expression domain. Continuous color bars show relative values within each map, not a shared numerical scale. Maps use saved results; no model was refitted. Tissue background: 10x Genomics, Adult Mouse Olfactory Bulb (CC BY 4.0).

### Supplementary Figure 2. Signed agreement of CoSR and expression-gradient vectors.

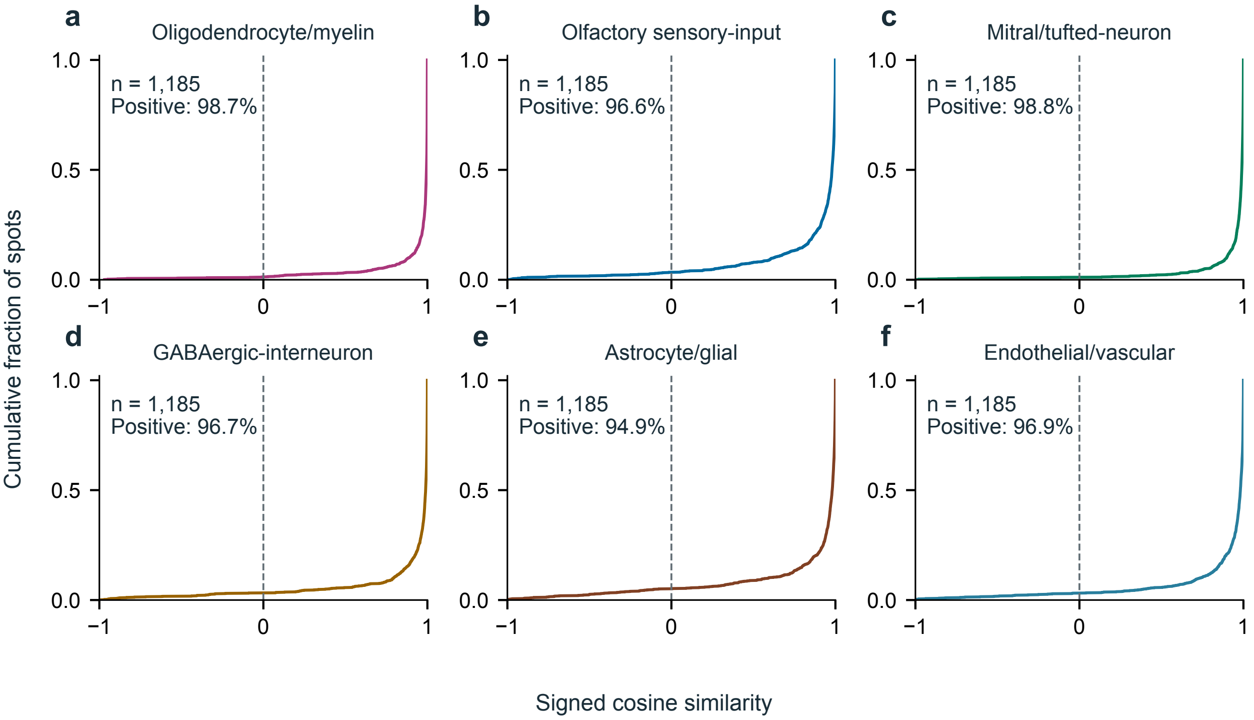


a–f follow the program order of Supplementary Fig. 1. Curves are exact empirical cumulative distributions of the 1,185 finite spot-pair signed-cosine values per program, without reliability or high-magnitude filtering. The vertical dashed line marks zero. Positive percentages count values greater than zero; positive cosine denotes an acute angle, while values near one indicate close same-direction alignment. These are internal comparisons derived from the same expression dataset.

### Supplementary Figure 3. Real program contrasts relative to matched random gene sets.

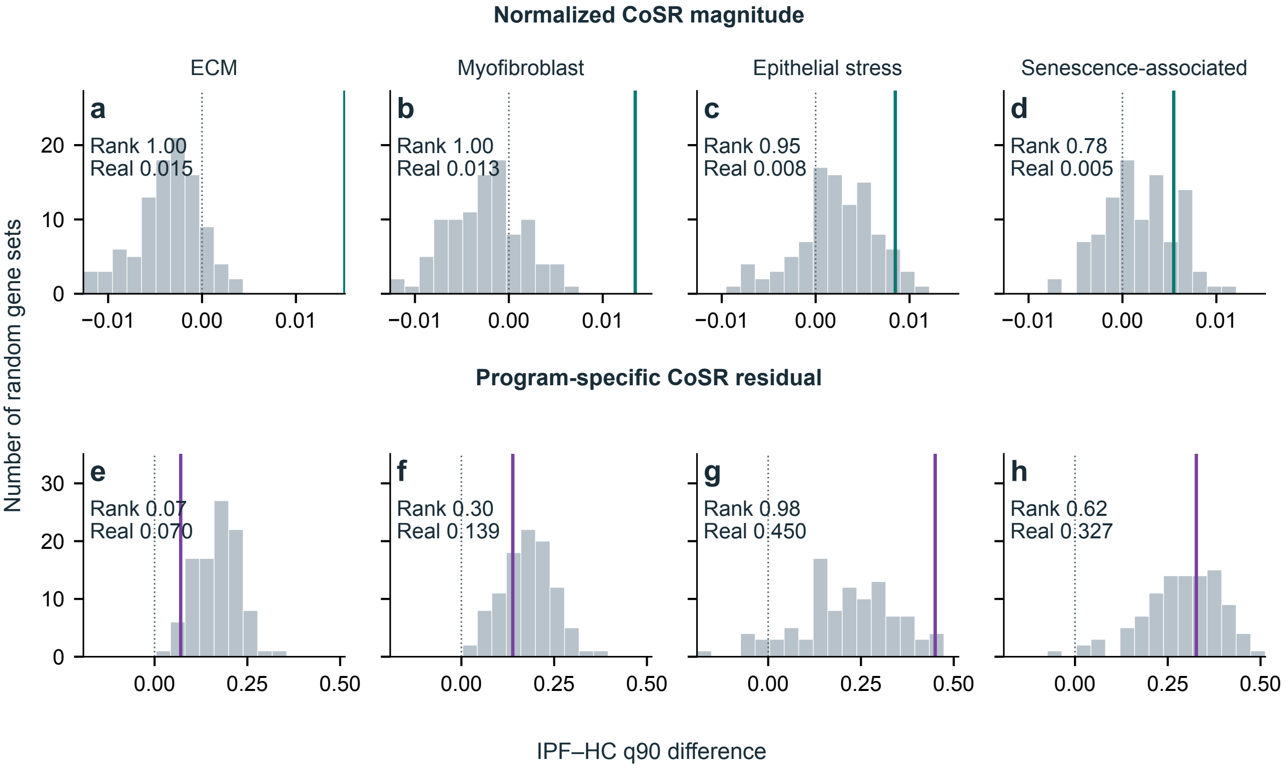


Columns show ECM, Myofibroblast, Epithelial stress and the senescence-associated program. a–d show IPF–HC q90 normalized-CoSR-magnitude differences; e–h show program-specific CoSR residual differences. Gray histograms contain 100 matched random-set contrasts per program; colored vertical lines mark real contrasts and dotted lines mark zero. Rank is the fraction of finite random contrasts no greater than the real contrast. Horizontal limits and bin edges are common within each row. The two rows represent different metrics and their numerical sizes should not be compared directly.
